# Non-canonical metal response proteins MYMR-3 (mycotoxin and metal-responsive-3) and NUMR-1/2 form distinct cytoplasmic and nuclear condensates

**DOI:** 10.64898/2026.12.02.770301

**Authors:** Braeden Raval, A. M. Gihan K. Athapaththu, Elijah Abraham, Taryn Gilgallon, Lauren Norwood, Keith P. Choe

**Affiliations:** Department of Biology, University of Florida, Gainesville, FL 32611, USA; Center for Natural Products, Drug Discovery and Development, University of Florida, Gainesville, Florida 32610, United States; Genetics Institute, University of Florida, Gainesville, FL 32610, USA

**Keywords:** PB1 domain, epidithiodiketopiperazine, chaetocin, biomolecular condensate, heavy metal

## Abstract

Six transition metals are required in roughly 40% of animal proteins requiring precise homeostasis. Canonical responses to metal toxicity are largely defined as expression of transporters and metallothionein chelators *via* transcription factor MTF1 in insects and vertebrates or HIZR-1 in *C. elegans*. NUMR-1/2 is a distinct cadmium responsive protein in *C. elegans* that forms condensates in nuclei of pharynx and intestine cells. AlphaFold identifies a PB1 β-grasp fold in NUMR-1/2 suggesting interactions with related proteins. Using Foldseek structural alignments, we identify MYMR-3 (mycotoxin and metal responsive) as a NUMR-1/2 paralog that shares an N-terminal PB1 fold, disordered C-terminal tail, and histidine-rich sequence with the potential for metal interactions. We recently discovered that zinc-displacing mycotoxins found in natural environments with *Caenorhabditis sp.* are potent inducers of *numr-1/2*. RNAseq demonstrates that mycotoxin chaetocin discriminates metal-responses as it induces *mymr-3*, *numr-1/2,* and a subset of other cadmium-response genes while suppressing HIZR-1-dependent metallothioneins. Activation of *mymr-3* transcription is largely specific to the pharynx and conditions that disrupt zinc homeostasis. Surprisingly, endogenously tagged MYMR-3::GFP forms condensates outside the nucleus that are distinct from previously characterized cytoplasmic P-bodies and stress granules. Deletion of *mymr-3* alone causes no obvious phenotypes and only increases sensitivity to chaetocin when combined with deletion of *numr-1/2* consistent with the two proteins functioning in parallel mechanisms in distinct organelles. Taken together, our study expands metal homeostasis responses to include PB1 fold and histidine-rich proteins that are enriched in nuclear and cytoplasmic condensates and can be regulated independently of MTF1 and HIZR-1.

## INTRODUCTION

Biometals (e.g., zinc and copper) in metalloproteins stabilize folding and catalyze reactions that are essential to nearly all physiological processes. Zinc stabilizes folding in roughly 10% of animal proteins permitting interactions with DNA, RNA, and other proteins (Mccall *et al*. 2000; Kiouri *et al*. 2025). Excess zinc competes with other metals in metalloproteins and transporters (Waldron *et al*. 2009). Cadmium is an industrial and environmental contaminant listed 3^rd^ in the CDC toxic substance priority list and causes broad toxicity by displacing zinc in metalloproteins (Hartwig 2001; Pinter and Stillman 2015). Metal ions within metalloproteins are also targets for secondary metabolites of microbes, fungi, plants, host-defense proteins, and medicines (Renfrew 2014). Despite its broad importance, metal homeostasis is narrowly understood. Only two toxic metal response transcription factors have been identified in animals: MTF1 (metal regulatory transcription factor) in insects and vertebrates and HIZR-1 (high zinc activated nuclear receptor) in *C. elegans* (Rutherford and Bird 2004; Warnhoff *et al*. 2017). MTF-1 and HIZR-1 function as metal sensors to regulate expression of canonical metal transporters and metallothionein chelators. Other biometal sensors remain to be discovered as many other metal response genes are regulated independently of HIZR-1 and MTF-1 (Cousins *et al*. 2003; Moore *et al*. 2003; Rutherford and Bird 2004; Waldron *et al*. 2009; Earley *et al*. 2021); for comparison, bacteria and yeast have multiple sensors tuned to distinct metal ions and homeostasis mechanisms (Waldron *et al*. 2009).

In 2010, a pair of identical genes named *numr-1/2* (nuclear localized metal responsive) was identified in *C. elegans* that are induced by cadmium, silver, or excess zinc or copper but not by other stressors (Cui *et al*. 2007; Tvermoes *et al*. 2010). There is no HIZR-1 binding motif in the *numr-1/2* promoter and *numr-1/2* mRNA can be induced strongly by cadmium in *hizr-1* loss of function mutants consistent with other regulation pathways (Roh *et al*. 2015; Earley *et al*. 2021). NUMR-1/2 is localized exclusively to the nucleus and predominantly in the intestine and pharynx, tissues in direct contact with environmental contaminants (Tvermoes *et al*. 2010; Wu *et al*. 2019; Abraham *et al*. 2024; Hong *et al*. 2024). Biometal homeostasis in the nucleus is especially important as zinc stabilizes the folding of zinc-finger proteins that regulate transcription and early processing of RNA (Laity *et al*. 2001; Wu *et al*. 2019; Frings *et al*. 2024). Overexpression of *numr-1/2* promotes longevity and survival of cadmium by unknown mechanisms (Tvermoes *et al*. 2010).

Cadmium is broadly toxic and activates several stress responses (Cui *et al*. 2007; Tvermoes *et al*. 2010; Wu *et al*. 2019; Earley *et al*. 2021; Tabarraei *et al*. 2023; Islam 2026). To identify more specific inducers, we recently screened over 40,000 predominantly natural compounds for activation of *numr-1/2* (Abraham *et al*. 2024). Mycotoxin epidithiodiketopiperazine (ETP) chaetocin induces *numr-1/2* over ten-fold more potently than cadmium and with far less toxicity (Abraham *et al*. 2024). ETPs are fungal-specific toxins with unique disulfide-bridged piperazine rings that target zinc within metalloproteins (Cook *et al*. 2009; Liu *et al*. 2024). ETPs contribute to mold pathogenicity and are being investigated for anticancer activity (Fox and howlett 2008; Jiang and Guo 2011; Cherblanc *et al*. 2013; Chiba *et al*. 2015; Wen *et al*. 2019; Wang *et al*. 2021). Growth of *numr-1/2* mutants is highly sensitive to chaetocin analog chetomin, and Chaetomiaceae fungi inhabit the same humic environments as *Caenorhabditis sp.* raising the possibility that NUMR-1/2 functions to promote ETP resistance in nature (Abraham *et al*. 2024).

Cadmium disrupts RNA processing, and we and others have shown that *numr-1/2* is induced by disruption of transcription or steps of RNA metabolism that occur in nuclei (Wu *et al*. 2019; Hong *et al*. 2024); bZIP transcription factor NOSR-1 was recently shown to be required for *numr-1/2* expression under these conditions (Hong *et al*. 2024). Loss of *numr-1/2* alters global mRNA splicing without suppressing expression of cadmium response genes suggesting a role in early processing of RNA downstream from transcription (Wu *et al*. 2019). Therefore, NUMR-1/2 may function downstream from NOSR-1 when RNA processing is disrupted.

NUMR-1/2 lacks transmembrane domains found in transporters and cysteine-rich sequences found in metallothioneins (Tvermoes *et al*. 2010; Wu *et al*. 2019). Earlier secondary structure predictions suggested that the N-terminus of NUMR-1/2 resembled an RNA recognition motif (Wu *et al*. 2019). Here, Alphafold3 identifies an N-terminal PB1 (Phox and Bem) fold with >90% confidence (Fig. 1A-B). PB1 domains are eukaryotic ubiquitin-like β-grasp folds that mediate heterotypic or homotypic interactions suggesting binding between NUMR-1/2 and other PB1-domain proteins (Moscat *et al*. 2006; Sumimoto *et al*. 2007; Jakobi *et al*. 2020; Berkamp *et al*. 2025). Traditional sequence-based BLAST searching fails to identify paralogs of NUMR-1/2 consistent with rapid evolution of PB1 and disordered sequence (Brown *et al*. 2011; Mutte and Weijers 2020). Alternatively, Foldseek identifies the N-terminus of uncharacterized protein W03G1.5 as the second highest folding similarity match to the PB1 of NUMR-1/2 (Fig. 1A-B). W03G1.5 is co-induced with *numr-1/2* and we name it MYMR-3 (mycotoxin and metal responsive) (Wu *et al*. 2019; Earley *et al*. 2021; Abraham *et al*. 2024). The C-terminal tails of NUMR-1/2 and MYMR-3 have low complexity and are predicted to have intrinsically disordered regions (IDRs) (Fig. 1). IDRs can promote biomolecular condensation (Ward *et al*. 2004; Martinelli *et al*. 2019), algorithm PICNIC (proteins involved in condensates in cells) predicts that NUMR-1/2 and MYMR-3 are condensate proteins (0.75 and 0.77 out of 1.00, respectively) (Hadarovich *et al*. 2024), and GFP-tagged NUMR-1/2 forms nuclear condensates (Tvermoes *et al*. 2010; Hong *et al*. 2024). Biomolecular condensates concentrate proteins, RNA, and small molecules (Alberti and Hyman 2021) and nuclear condensates organize multiple steps of RNA processing (Lacroix and Audas 2022). NUMR-1/2 has serine and arginine-rich sequences found in RNA binding proteins (Tvermoes *et al*. 2010; Wu *et al*. 2019; Zheng *et al*. 2020); MYMR-3 has a serine-rich domain but lacks Arg-rich sequence (Fig. 1B). The disordered tails of NUMR-1/2 and MYMR-3 include His/Gly-rich domains and MYMR-3 also has His-repeats (Figs. 1A-B). Synthetic His-rich tags are used for metal affinity purification, but little is known about their natural functions (Aziz *et al*.; Gupta *et al*. 2002; Favreau *et al*. 2007; Uchida *et al*. 2022; Essig *et al*. 2024). His/Gly-rich sequences are being investigated as metal chaperones in diverse plant and animal proteins (Gupta *et al*. 2002; Bosshart and Heinzelmann 2003; Favreau *et al*. 2007; Ronca and Raggi 2015; Brasili *et al*. 2016; Wa Tly *et al*. 2022).

**Figure 1.**
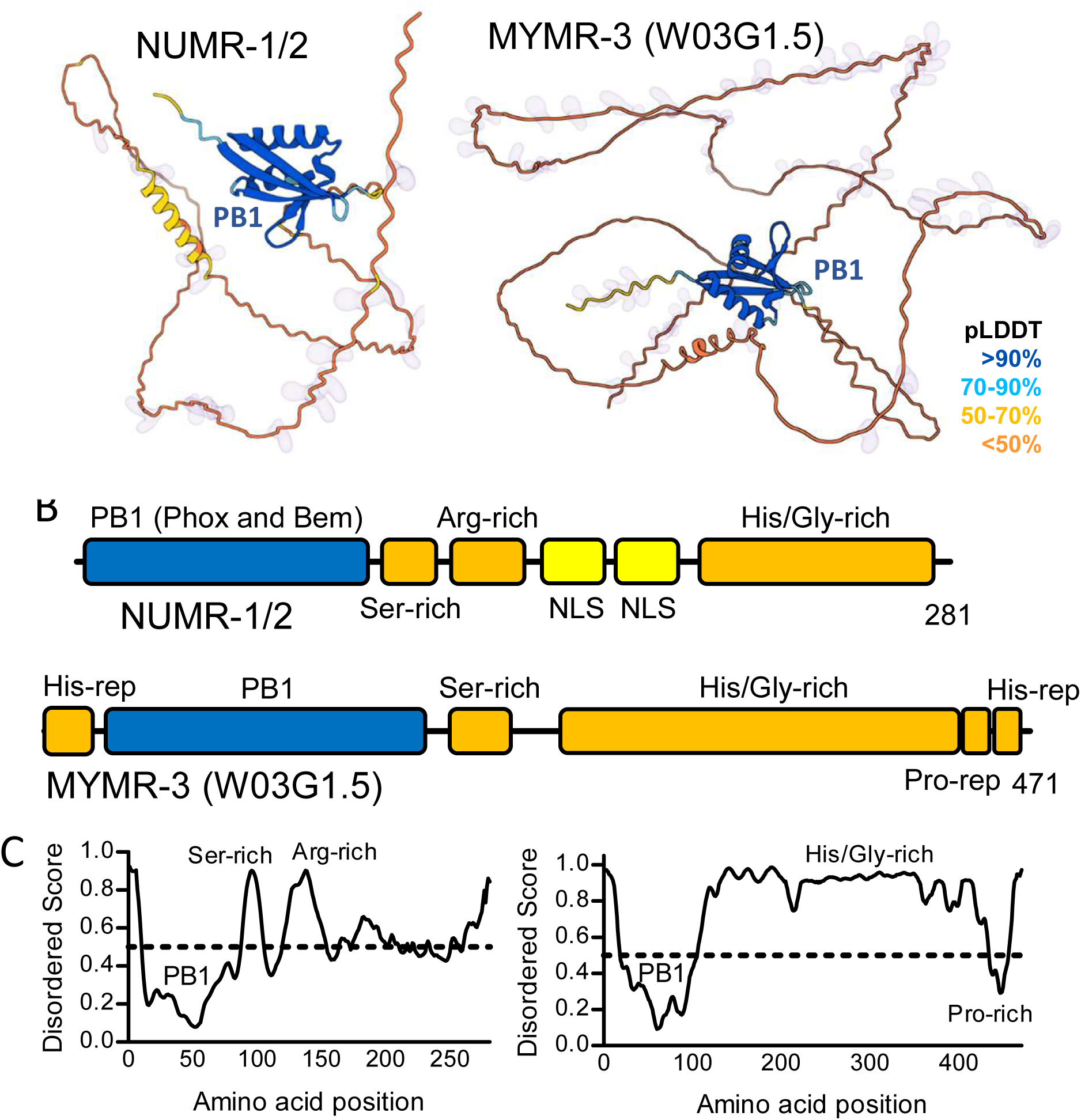
NUMR-1/2 and MYMR-3 (W03G1.5) have PB1 and histidine-glycine rich disordered domains. (A) Alphafold3 models with predicted PB1 and histidine residues (space filling) marked. NLS, nuclear localization sequence; rep, repeat. (B) Linear domain models. (C) Plots of PrDOS disorder predictions.

Here, we compare transcriptomic responses to chaetocin and cadmium and characterize regulation, expression, and function of MYMR-3 relative to NUMR-1/2. Chaetocin suppresses metallothioneins while strongly inducing *mymr-3* and *numr-1/2* consistent with discrimination of distinct metal-responses. Like *numr-1/2*, *mymr-3* transcriptional reporters are expressed in the pharynx and are induced strongly by metal-displacing conditions (cadmium, excess copper or zinc, and mycotoxin ETPs) but not by other abiotic stressors. Unlike *numr-1/2*, *mymr-3* reporters are not active in the intestine. *mymr-3* and *numr-1/2* are induced strongly by cadmium and ETP mycotoxins in *hizr-1* and *nosr-1* mutants consistent with an alternative upstream regulatory pathway. Endogenous single-copy tagged MYMR-3::GFP forms condensates in the cytoplasm away from NUMR-1/2 in the nucleus. MYMR-3 condensates are also distinct from previously characterized cytoplasmic P-bodies and stress granules. Worms with a complete deletion of *mymr-3* are superficially wild type and are not hypersensitive to zinc-displacing conditions. When combined with *numr-1/2* deletion, loss of *mymr-3* reduced growth of larvae in chaetocin consistent with the two genes functioning in parallel mechanisms within distinct organelles.

## MATERIALS AND METHODS

### Protein domain and structure predictions

NUMR-1/2 and MYMR-3 protein sequences were downloaded from WormBase.org and structure and disordered regions were predicted with Alphafold3 and PrDOS, respectively using default settings (Ishida and Kinoshita 2007; Jumper *et al*. 2021).

### C. elegans strains and culture conditions

Unless stated otherwise, all *C. elegans* strains (Table S1) were maintained at 20°C on nematode growth medium (NGM) agar plates with OP50 bacteria using standard methods (Brenner 1974). *mymr-3(syb10503)* is a complete deletion generated by SunyBiotech using CRISPR Cas-9; the mutation was sequence verified. We sequenced and outcrossed *nosr-1(tm10035)*; it is a deletion in exon 1 causing a frameshift resulting in a predicted truncation of the protein after amino acid 85 removing amino acids 86-294 that include a conserved bZIP domain predicted to mediate DNA interactions. We described and characterized the complete *numr-1;numr-2(sybDf10)* deletion previously (Abraham *et al*. 2024).

### Transgenic strain generation

The *mymr-3* transcriptional reporter was made by injecting a PCR fusion of 1.82 bp genomic sequence upstream from the W05G1.5 start codon, which includes the entire intergenic region, to *wrmSclarlet::tbb-2* 3’UTR copied from plasmid pSAH51 (a gift from Christian Froekjaer-Jensen, Addgene plasmid #200327). The *numr-1p::GFP* transcriptional reporter includes the entire upstream intergenic region as we described previously (Wu *et al*. 2019). A *mymr-3* translational reporter was made by SunyBiotech using CRISPR Cas-9 to replace the stop codon with GFP coding sequence. Rescue and control lines were generated by injecting N2 and *mymr-3(syb10503);numr-1;numr-2(sybDf10)* worms with 30 ng/μl of a *mymr-3* gDNA PCR fragment that includes 1.97 kb of upstream promoter, coding region, and 383 bp of downstream sequence including then entire 3’UTR.

### Whole-transcriptome RNA sequencing

N2 worms were synchronized at the L1 larval stage and grown on OP50 on NGM agar until the late L4 to young adult stage. Worms were collected and washed in liquid NGM buffer and exposed to 25 μM chaetocin or vehicle control DMSO in 5 ml of NGM buffer in a 15 ml tube while rotating at 20°C for 5 h with heat-treated OP50 at an OD600 of 1.25 as described previously (Abraham *et al*. 2024). After exposure, worms were washed with NGM buffer and total RNA was purified with an RNAqueous-Micro Total RNA isolation kit (ThermoFisher Scientific, AM1931) and sent to the University of Florida ICBR Genomics facility for oligo(dT) library construction and Illumina NovaSeq 6000 sequencing of paired-end 150 bp reads. Between 47-61 million reads were obtained from each sample, and raw sequence data is available at Gene Expression Omnibus (GSE229045). Using the Galaxy platform, reads were processed, filtered, and mapped to genome ce10 with FastQC and Bowtie2 (Galaxy 2026). Differential expression analysis was carried out using EdgeR with defaults including a minimum of 1 CPM (counts per million). Gene set enrichment for gene ontologies and phenotypes was conducted within WormBase.org (Angeles-Albores *et al*. 2018).

### RT-qPCR measurements

Worms were synchronized by standard bleach treatment and grown to the late L4 stage on OP50 agar plates. Worms were collected, washed, and transferred to 96-wells using 0.025% Triton X-100 in NGM buffer to minimize adherence to plastic. In 96-wells, worms were fed with heat-treated OP50 (5 min at 56°C, final OD_600_ 1.2-1.5) and exposed to compounds or vehicle controls. Worms were processed as we described previously (Scolaro *et al*. 2019; Rodriguez Mendoza *et al*. 2022; Abraham *et al*. 2024). Briefly, worms were transferred to the surface of agar plates by pipet; for each replicate, ten young adult worms were picked to tubes containing lysis buffer and proteinase K and frozen immediately by placement in a pre-chilled rack in an ultracold freezer. This method is selective for developmental stage and condition and minimizes changes in expression caused by bulk collection and washing. Worms were lysed at 65°C for 11 min and proteinase K was inactivated according to manufacturer recommendations. After lysis, genomic DNA was digested with DNase (Thermo Fisher AM1907 or EN007) and cDNA was synthesized with GoScript Reverse Transcriptase (Promega A5001) according to manufacturer protocols. qPCR assays were run with Forget-Me-Not Master Mix (Biotium 31044) in an Eppendorf Realplex 2 or BioRad CFX96 machine. Gene expression was normalized to housekeeping gene *rpl-2* and to a value of 1.0 for controls with the delta-delta Ct method. For the time course, treatment samples were compared to time matched vehicle controls except that 2 h controls were used for both 0.75 h and 2.0 h treated samples. Primers are listed in Table S2.

### Fluorescent Reporter Imaging and Analysis

Worms were exposed to compounds diluted in liquid NGM buffer with heat-treated OP50 as described above except that 10 mM MOPS replaced phosphate for copper and zinc to prevent precipitation. Conditions were the same for starvation, but bacteria was omitted. Worms were exposed to heat (33°C for 4h in a water bath) on parafilm-sealed OP50 agar plates floating on a water bath. Worms on agar plates without bacteria were exposed to UV radiation (350 J/m^2^) from a Stratalinker 1800 and recovered on OP50 agar plates. After 18-24 h of exposure, worms were anesthetized in 10-20 mM azide on 1.5% agarose pads and imaged with an Olympus BX60 and Zeiss AxioCam MRm camera. For transcriptional reporters, average fluorescence in the posterior pharynx bulbs was quantified with ImageJ v1.54g. For colocalization of translational reporters with cell biology markers, worms were anesthetized with 100 mM tetramisole or levamisole on 1.5% agarose pads and imaged with the same microscope as transcriptional reporters or with a Nikon Eclipse Ti microscope with Crest X-Light V3 spinning disk confocal. Images are representative of at least 30 worms from at least two independent trials per condition. For Hoechst staining, worms were permeabilized in a few μl of 100% ethanol by replacing the solution at least two times, stained in 5 μg/mL Hoechst 33342 in NGM buffer for 10 minutes, and destained in NGM buffer prior to mounting agarose pads.

### Growth Assays

For growth assays, worms were bleach synchronized and transferred to OP50 in NGM buffer (final OD600 2-2.25, 0.025% Triton X-100) in 96-well plates at the L1 stage and raised at 20°C inside humidified chambers as we described recently (Abraham *et al*. 2024). After two days, the relative extinction coefficient of worms was measured using an LP sampler and COPAS Biosort and averaged for each well.

### Statistical analyses

RT-qPCR, fluorescence, and worm size data were analyzed with Students *t-tests* and P-values and were corrected for multiple comparisons with Benjamini-Hochberg adjustments. Underlying numeric data are available at https://doi.org/10.6084/m9.figshare.35160901.

## RESULTS AND DISCUSSION

### Chaetocin activates a subset of cadmium-responsive genes and suppresses metallothioneins

Chaetocin is the most potent known inducer of *numr-1/2* and is likely a natural toxin for free-living nematodes (Abraham *et al*. 2024). We exposed worms to 25 µM for 5 h and performed RNAseq to characterize the transcriptomic response. Expression of 279 genes changed at least 2-fold with an FDR ≤ 0.05; 228 upregulated and 51 downregulated by chaetocin (Table S3). Among a more selective list of 148 genes upregulated at least 3-fold, enrichment analysis in WormBase found overrepresentation of genes involved in defense against microbes and xenobiotic detoxification consistent with activation of mycotoxin defenses (Fig. 2A). Interestingly, the most enriched phenotype category was genes previously shown to promote resistance to cadmium (Fig. 2A) (Cui *et al*. 2007).

**Figure 2.**
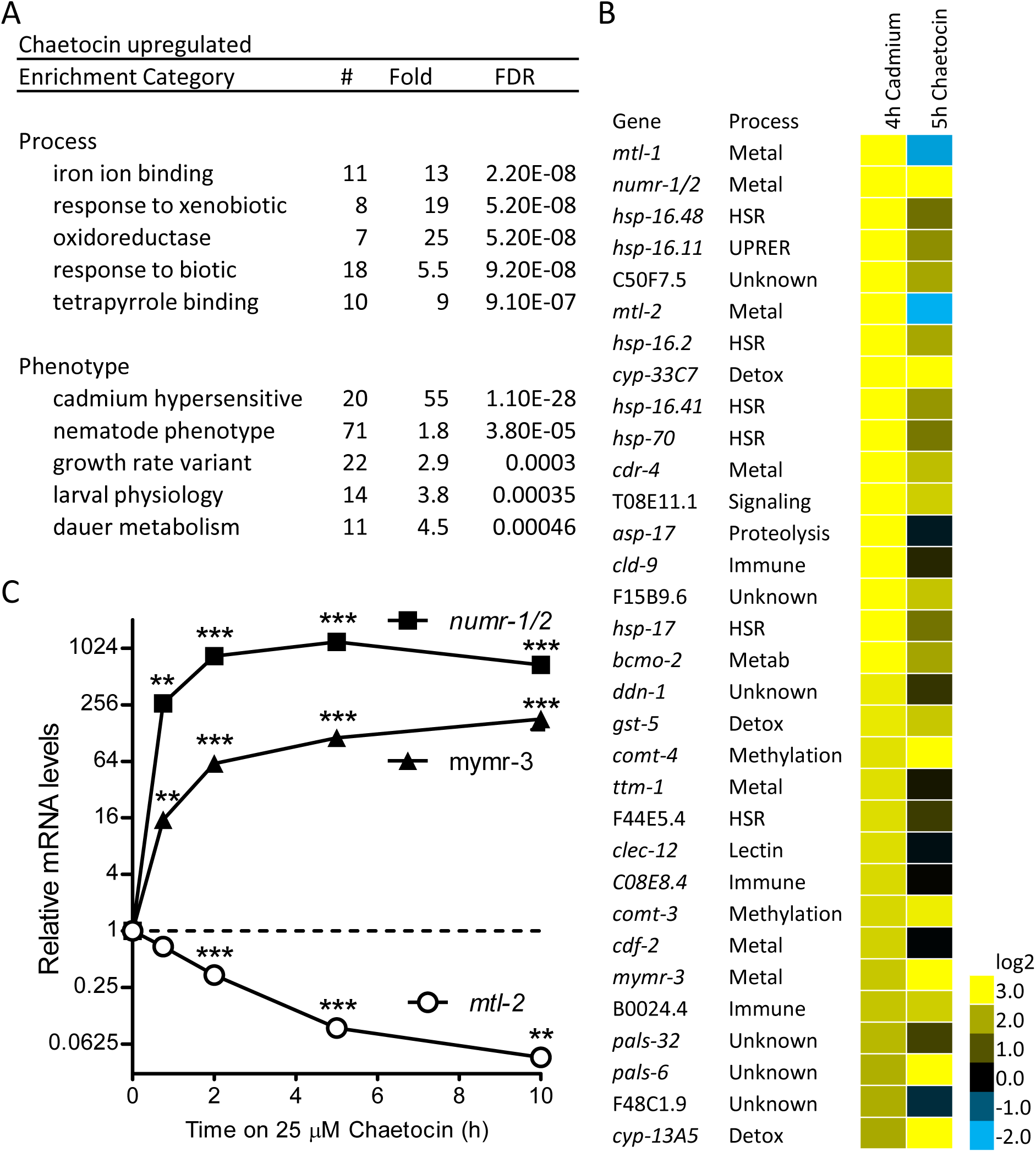
Chaetocin affects a subset of cadmium-activated genes. (A) Processes and phenotypes enriched among genes upregulated at least 3-fold by 25 µM chaetocin; Fold (fold enrichment), FDR (false discovery rate). (B) Heat map of relative expression changes for 32 high-confidence cadmium-response genes compared to 5 h of 25 μM chaetocin. Metal (metal homeostasis), HSR (heat shock response), Metab (metabolism), Detox (detoxification), UPRER (unfolded protein response in endoplasmic reticulum), Methyl (methyltransferase). (C) Relative mRNA levels measured with RT-pPCR in worms exposed to 25 μM chaetocin; normalized to a vehicle control mean of 1.0. Mean±SE. N = 4-6 replicate samples of 10 worms from one trial. **P < 0.01, ***P < 0.001 relative to vehicle controls normalized to 1.0.

Several studies have measured transcriptomic responses to cadmium in *C. elegans* (Cui *et al*. 2007; Tvermoes *et al*. 2010; Wu *et al*. 2019; Earley *et al*. 2021) yielding a validated list of 122 genes that are consistently upregulated by cadmium (Earley *et al*. 2021). Transcripts for 64 genes in this cadmium responsive list were detected in our RNAseq analysis and 34 were induced by chaetocin at least 2-fold representing an 86-fold enrichment over random chance (*P = 0*). Figure 2B is an expression heatmap for the 34 genes most induced by 4 h exposure to 100 μM cadmium (Earley *et al*. 2021) next to fold changes for 5 h of 25 µM chaetocin. Genes induced the greatest by both cadmium and chaetocin include *numr-1/2*, cytochrome P450 gene *cyp-33C7*, lysosomal membrane protein gene *cdr-4,* catecholamine metabolic genes (*comt-3* and *4*), heat shock proteins, and uncharacterized *mymr-3* (W03G1.5). Chaetocin had little to no effect on expression of low zinc activated transport genes *zipt-2.1* and *zipt-7.1* or high zinc activated transporter genes *cdf-2* and *ttm-1* (Table S3, <1.3-fold changes).

Chaetocin strongly suppressed cadmium-induced metallothionein genes *mtl-1* and *mtl-2* (Fig. 1B), which we observed previously with chaetocin and analog chetomin (Abraham *et al*. 2024). Metallothioneins store excess zinc and copper in addition to detoxifying cadmium (Winge *et al*. 1975). During cadmium exposure, elevated metallothionein sequesters the toxic metal. During chaetocin exposure, reduced metallothionein is expected to liberate stored zinc and copper that could help restore the function of metalloproteins damaged by displacement (Cook *et al*. 2009). Using RT-qPCR, we conducted a time course and found that 25 μM chaetocin induced *numr-1/2* and *mymr-3* by 267 and 10-fold in 45 min, respectively (Fig. 2C); *mtl-2* mRNA decreased gradually by 20-fold over 10 h. In summary, RNAseq data indicates that chaetocin discriminates between metal homeostasis responses; it induces some cadmium-responsive genes, e.g., *numr-1/2*, *mymr-3, cdr-4,* and *comt-3* and *4,* but suppresses canonical metallothionein chelator genes and has little to no effect on transporter genes.

We recently observed strong upregulation of a gene encoding a disordered and histidine-rich zinc-binding protein (HRG) in human HCT116 colon-derived cells exposed to chaetocin and chetomin (Abraham *et al*. 2024). Three human metallothionein genes (MT1E, MT1X, and MT2A) were also downregulated suggesting that disruption of metal homeostasis may be a fundamental effect of these mycotoxins in animal cells (Abraham *et al*. 2024).

### Chaetocin can induce numr-1/2 and mymr-3 in hizr-1 and hsf-1 loss of function worms

Activation of *numr-1/2* and *mymr-3* was previously shown to occur in worms with a *hizr-1(am285)* loss of function allele exposed to cadmium (Earley *et al*. 2021). As shown in Fig. S1A, *hizr-1(am285)* reduced basal expression of *mymr-3* but had little to no effect on the ability of chaetocin to induce *mymr-3* or *numr-1/2.* We previously demonstrated thar *hsf-1 RNAi* had a partial and likely indirect effect on *numr-1/2* mRNA induction by cadmium (Wu *et al*. 2019). Here, the same *hsf-1 dsRNA* clone had no effect on *mymr-3* or *numr-1/2* mRNA induction by chaetocin (Fig. S1B).

### mymr-3 expression is less sensitive to genetic disruption of integrator complex than numr-1/2

We previously reported that RNAi of core integrator complex subunit gene *ints-4* mimicked many of the transcriptome responses to high cadmium (300 μM for 24 h) including robust induction of *numr-1/2* (Fig. 1B) and broad disruption of mRNA splicing (Wu *et al*. 2019). As shown in Figures S1C and D, *ints-4* RNAi and a temperature sensitive loss of function mutation in *ints-6* induce *numr-1/2* mRNA over 80-fold but only increased *mymr-3* mRNA 3-fold. Therefore, *mymr-3* expression may be less sensitive to errors in RNA processing than *numr-1/2*.

### mymr-3 is expressed in the pharynx and a subset of head and tail neurons

We next explored the distribution of *mymr-3* expression by generating an extrachromosomal array *mymr-3p::wrmScarlet* reporter that included the entire upstream genomic region. As shown in Figure S2, *mymr-3p::wrmScarlet* fluorescence is specific to the pharynx and a subset of neurons in the head and tail that resemble sensory receptors. Distribution of *mymr-3p::wrmScarlet* fluorescence overlaps with *numr-1p::GFP* in the pharynx and head neurons, but not the intestine (Fig. S2) matching single-cell RNAseq data for adults (Ghaddar *et al*. 2023).

### Metals and dimeric ETP mycotoxins induce mymr-3 expression in the pharynx

Activation of *numr-1/2* promoter and mRNA is specific to compounds known to displace functional biometals (e.g., heavy metals, ETP mycotoxins, tannic acid) and disruption of nuclear RNA processing (Tvermoes *et al*. 2010; Wu *et al*. 2019; Abraham *et al*. 2024; Hong *et al*. 2024); *numr-1/2* is not activated by other stressors (Tvermoes *et al*. 2010). Here, we used *mymr-3p::wrmScarlet* to explore conditions and tissues that induce *mymr-3*. Fluorescence intensity of *mymr-3p::wrmScarlet* increased in the pharynx when we exposed worms to cadmium or excess copper or zinc but we did not observe fluorescence in the intestine (Fig. 3); greater levels of these metals were too toxic to assay. We recently found that *numr-1p::GFP* was strongly induced in the intestine and pharynx by ETP dimers chaetocin and chetomin but not by ETP monomer gliotoxin (Abraham *et al*. 2024). Here, *mymr-3p::wrmScarlet* fluorescence in the pharynx was strongly induced by chaetocin and chetomin and weakly by gliotoxin (Fig. 4); *mymr-3p::wrmScarlet* fluorescence was again absent from the intestine. We previously found that *numr-1/2* can be induced by metal-binding polyphenol tannic acid (Abraham *et al*. 2024) and here we also observe activation of *mymr-3p::wrmScarlet* (Fig. S3A). These results indicate that the *mymr-3* promoter is induced by that same metals and metal-binding compounds as *numr-1/2* but is largely restricted to the pharynx.

**Figure 3.**
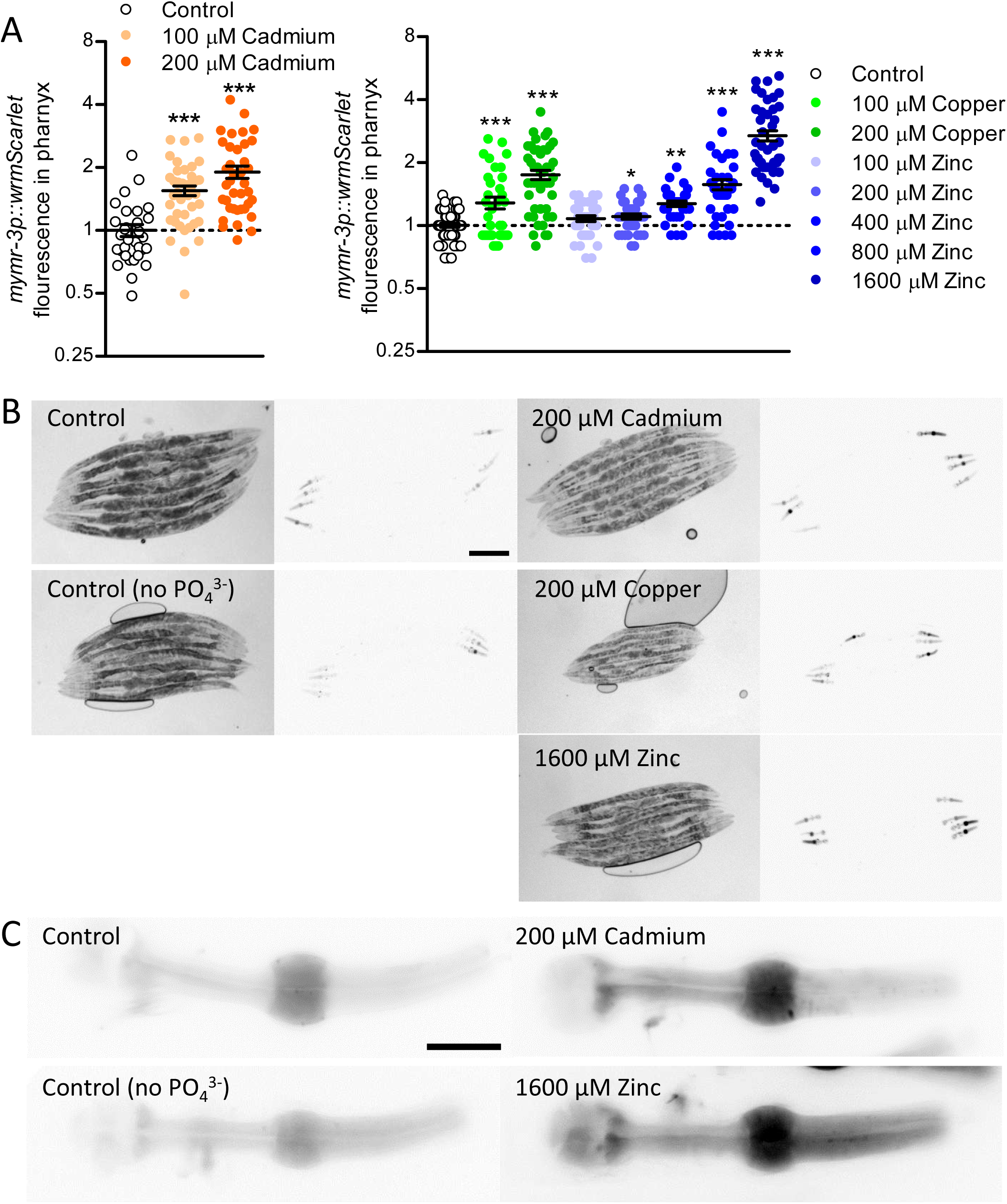
Cadmium and excess copper or zinc activate *mymr-3* in the pharynx. (A) Relative *mymr-3p::wrmScarlet* fluorescence in the posterior pharynx bulb. Mean ± standard error normalized to 1.0 for vehicle controls. N = 31–58 individual worms from two to three trials at each concentration. (B and C) Representative bright field and inverted fluorescence micrographs of *mymr-3p::wrmScarlet* worms exposed to metals. Scale bars are 200 (B) or 25 μm (C).

**Figure 4.**
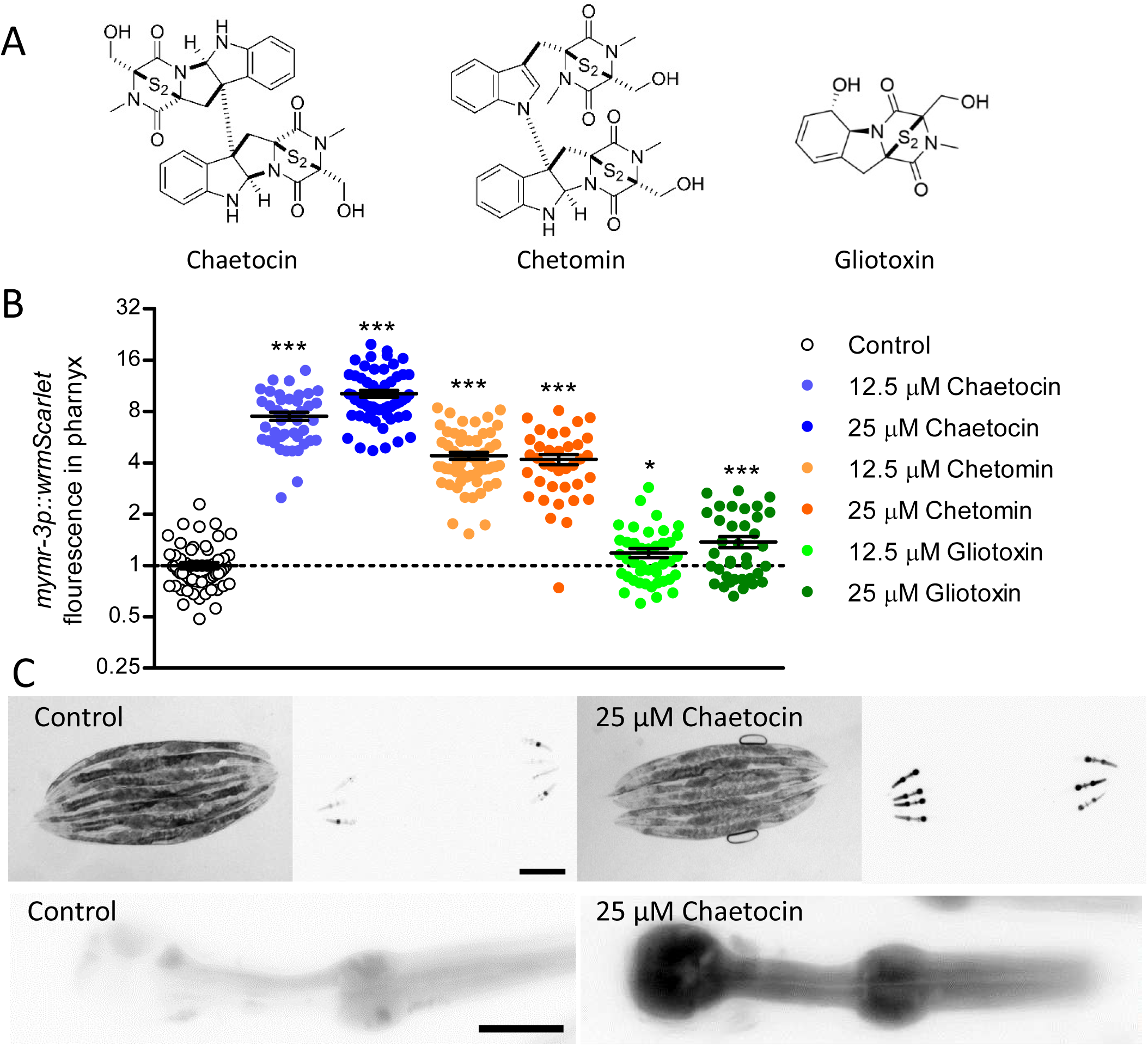
Dimeric ETPs chaetocin and chetomin induce *mymr-3* in the pharnyx. (A) Structures of mycotoxin ETPs. (B) Relative *mymr-3p::wrmScarlet* fluorescence in the posterior pharynx bulb. Mean ± standard error normalized to 1.0 for vehicle controls. N = 37–62 individual worms from two to three trials at each concentration. (B and C) Representative bright field and inverted fluorescence micrographs of *mymr-3p::wrmScarlet* worms exposed to metals. Scale bars are 200 (low magnification) or 25 μm (high magnification).

We hypothesize that the signal for *numr-1/2* and *mymr-3* activation may involve a protein(s) acting as a sensor(s) for zinc distribution. Zinc ions can be tightly coordinated by sulfhydryl tetrahedrons (Roe and Pang 1999). After reduction in cells, each chaetocin and chetomin molecule contains four sulfhydryl groups capable of coordination and displacement (Fig. 4A) (Cook *et al*. 2009); each gliotoxin has only two sulfhydryl groups (Fig. 4A). Once inside cells, cadmium would be expected to displace other metals from many proteins consistent with broad toxicity and co-activation of many stress responses in addition to *numr-1/2* and *mymr-3* (Cui *et al*. 2007; Tvermoes *et al*. 2010; Wu *et al*. 2019; Earley *et al*. 2021). The larger size and complex structures of chaetocin and chetomin would be expected to impart more specificity *via* distribution and induced fit consistent with less toxicity and more specific effects on gene expression (Fig. 2B) (Abraham *et al*. 2024). Polyphenols like tannic acid chelate metal ions and disrupt rRNA biogenesis and nucleolar structure (Kreber and Einhellig 1972; Lakey-Beitia *et al*. 2021).

Expression of *numr-1* was previously shown to be insensitive to pro-oxidants, heat shock, and endoplasmic reticulum stress (Tvermoes *et al*. 2010). To explore specificity of *mymr-3*, we tested diverse stressors including high osmolarity (250 mM NaCl), pro-oxidants and electrophiles (acylamide, arsenite, and paraquat), heat shock (4 h at 33°C), UV radiation (350 μJ/cm^2^), transcription inhibition (50 μM actinomycin D), endoplasmic reticulum stress (12 μM tunicamycin), and starvation (24 h). These doses were selected based on their published abilities to induce each relevant stress response without causing over 5% lethality (Tang *et al*. 2015; Wu *et al*. 2016; Wu *et al*. 2017; Dodd *et al*. 2018; Eren *et al*. 2022; Hong *et al*. 2024). Osmotic stress, acrylamide, paraquat, actinomycin D, and tunicamycin statistically increased *mymr-3p::wrmScarlet* fluorescence in the pharynx, but by less than 1.25-fold (Figs. S3 B-D). Starvation increased *mymr-3p::wrmScarlet* fluorescence by 1.8-fold and had no effect on *numr-1p::GFP* (Figs. S3E-F).

In summary, our *mymr-3p::wrmScarlet* reporter results indicate that *numr-1/2* and *mymr-3* are activated by the same metal stress conditions, but *mymr-3* is restricted to fewer tissues and is also activated by starvation. The lack of *mymr-3* promoter activity in the intestine under any condition is surprising as this organ is in direct contact with ingested compounds and is a major site of *numr-1/2* expression. Therefore, at least in the intestine, NUMR-1/2 is likely to function independent of MYMR-3.

### nosr-1 is not required for strong activation of mymr-3 by cadmium or chaetocin

A recent study identified a previously uncharacterized bZIP (basic leucine zipper) transcription factor named NOSR-1 (nucleolar stress response) that is required for activation of *numr-1/2* mRNA when transcription is disrupted by actinomycin D or RNAi of RNA quality control complex 3’-5’-exoribonuclease (Hong *et al*. 2024); surprisingly, NOSR-1 was not required for accumulation of GFP::NUMR-1 during exposure to cadmium consistent with an independent pathway. We obtained and outcrossed a public deletion allele of *nosr-1(tm10035)* that removes 50 bases within exon 1 and causes a frame-shift and pre-mature stop codon after amino acid 84 upstream from the bZIP domain. As expected for loss-of-function, *nosr-1(tm10035)* completely suppresses activation of the *numr-1* promoter *(numr-1p::GFP)* and accumulation of an endogenously-tagged GFP::NUMR-1 fusion protein when transcription is disrupted by actinomycin D (Figs. 5A-B). Consistent with an independent pathway during metal stress (Hong *et al*. 2024), we find that *nosr-1(tm10035)* does not prevent *numr-1p::GFP* activation by cadmium, chaetocin, or chetomin (Fig. 5C). Interestingly, *nosr-1(tm10035)* caused an increase in variance and a small 1.5-fold increase in basal *mymr-3p::wrmScarlet* fluorescence suggesting potential feedback interactions (Fig. 5D); regardless, *mymr-3p::wrmScarlet* was still induced by cadmium, chaetocin, and chetomin. Taken together, our results in Figures S1C-D and 5 suggest that *numr-1/2* and *mymr-3* are regulated by a yet to be identified mechanism separate from NOSR-1 and HIZR-1 under conditions that disrupt metal homeostasis.

**Figure 5.**
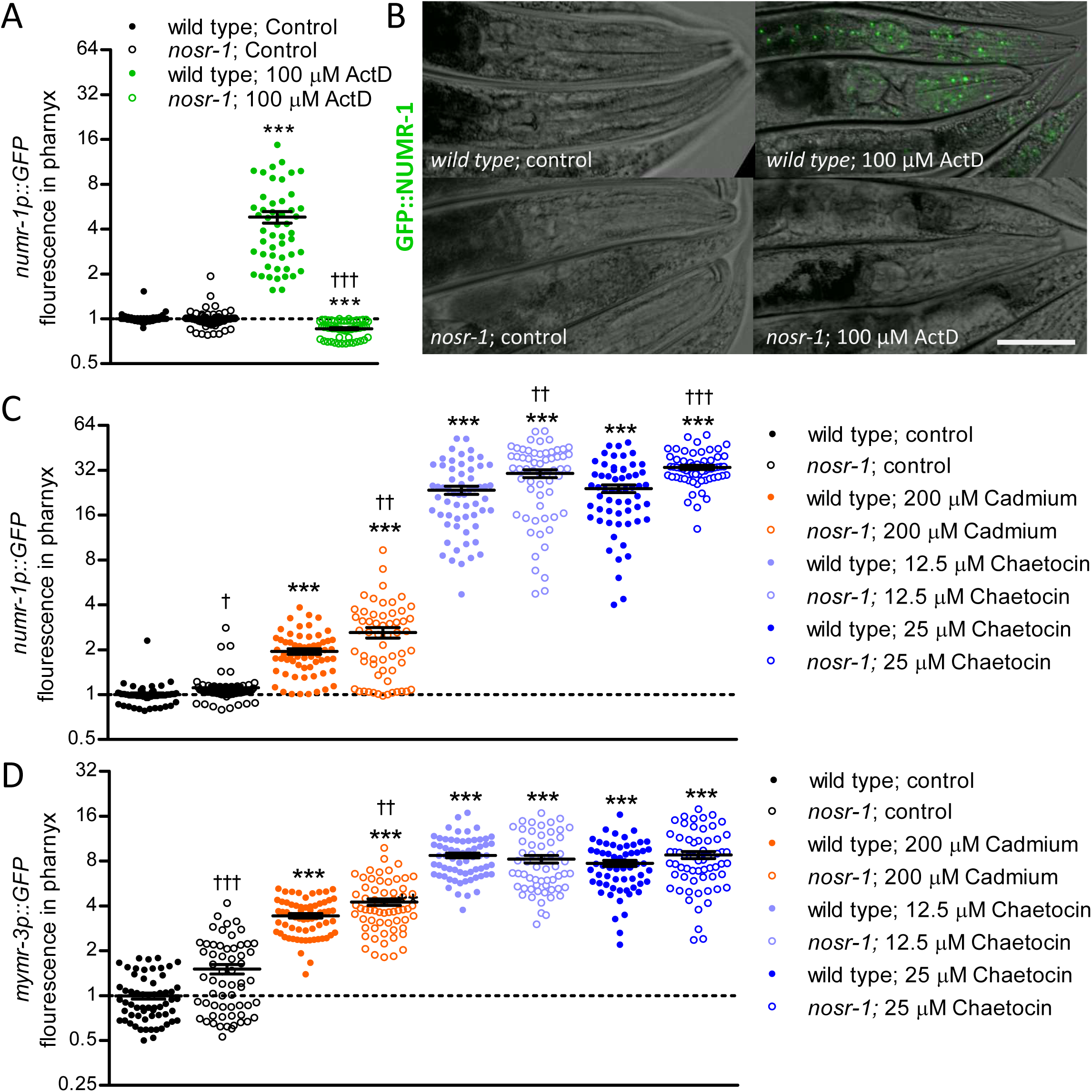
*nosr-1* is not required for activation *numr-1* and *mymr-3* by cadmium or chaetocin. (A, C) Relative *numr-1p::GFP* fluorescence in the posterior pharynx bulb of wild type or *nosr-1(tm10035)* worms. (B) GFP::NUMR-1 fluorescence merged with bright field; scale bar is 50 μm. (D) Relative *mymr-3p::wrmScarlet* fluorescence in the posterior pharynx bulb. (A, C-D) Individual worm data normalized to 1.0 for vehicle controls is plotted with mean ± standard error marked with bars. N = 30–61 individual worms from two to three trials for each treatment. \*\*\**P < 0.001* relative to vehicle controls of the same strain; ^†^*P < 0.05,* ^††^*P < 0.01,* and ^†††^*P < 0.001* relative to wild type worms with the same treatment.

### MYMR-3::GFP forms puncta outside of nuclei and mitochondria in the pharynx

We next obtained an endogenous GFP-tagged *mymr-3(syb10443)* allele generated with CRISPR Cas9. Under basal conditions, MYMR-3::GFP fluorescence is not detectable (Fig. 6A); 200 μM cadmium or 12.5 μM chaetocin induced MYMR-3::GFP in the pharynx with most of the signal within round and numerous puncta (Fig. 6A). Like *mymr-3p::wrmScarlet,* we did not observe MYMR-3::GFP inside the intestine. Some *mymr-3(syb10443)* worms were stained with DNA dye Hoescht 33342 to label nuclei; we cannot completely rule out rare exceptions but the vast majority of MYMR-3::GFP was clearly outside of nuclei when viewed with confocal Z-stacks (Fig. 6B). Alternatively, GFP::NUMR-1 condensates were always inside nuclei of the pharynx as reported previously for the intestine and hypodermis (Tvermoes *et al*. 2010; Hong *et al*. 2024). Therefore, MYMR-3 and NUMR-1/2 likely function in different compartments of pharynx cells and only NUMR-1/2 is expressed in intestine cells. Pharynx muscle cells have a high density of elongated mitochondria (Alvarez-illera *et al*. 2017). We crossed the GFP-tagged *mymr-3* with an endogenously-tagged mitochondria marker (SCPL-4::wrmScarlet) (Valera-alberni *et al*. 2024) to determine if MYMR-3 was associated. As shown in Figure S4A, MYMR-3::GFP occupies spaces between mitochondria.

**Figure 6.**
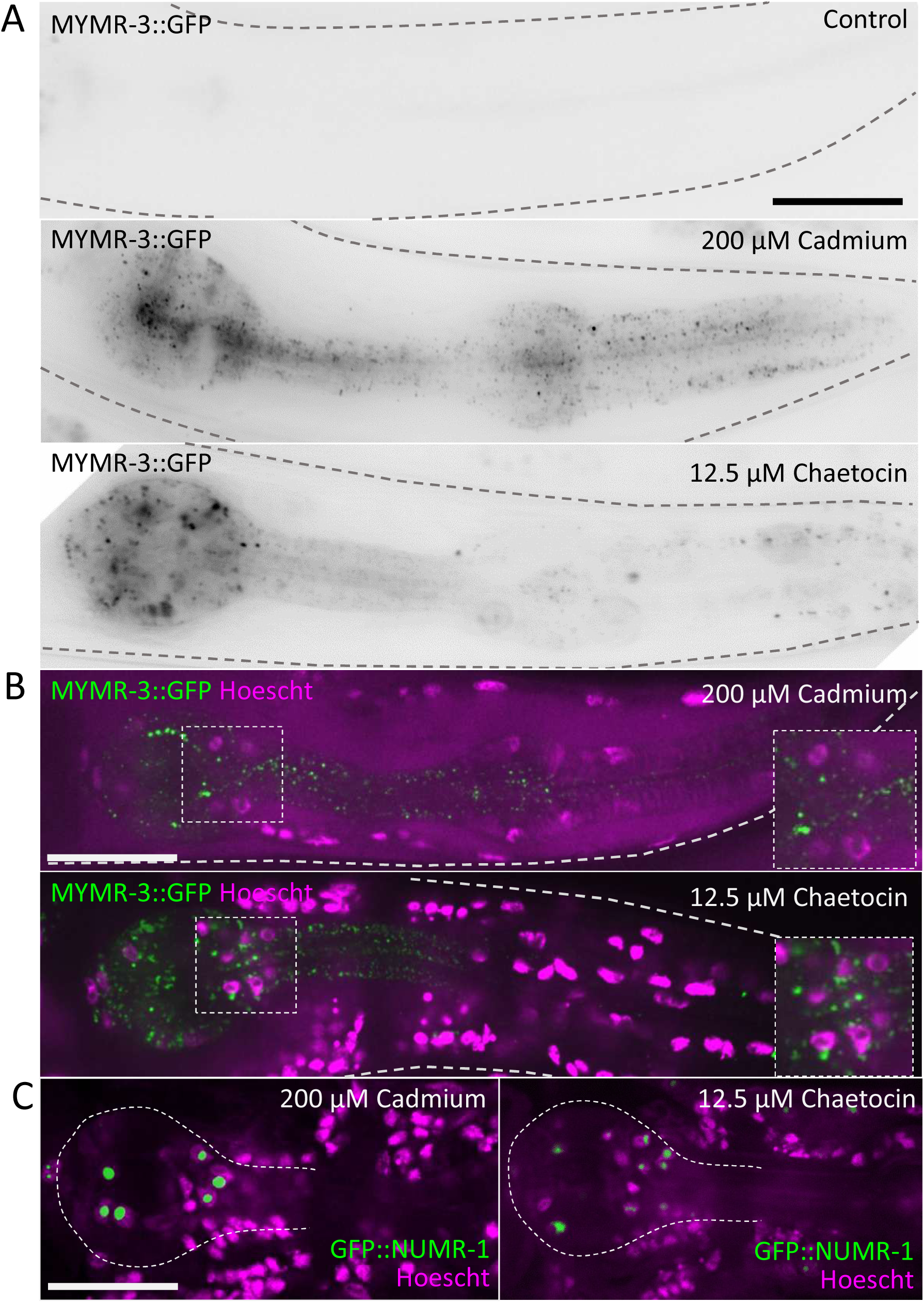
MYMR-3::GFP forms condensates outside of nuclei in the pharynx. (A-B) Representative fluorescent images of worms expressing endogenously tagged MYMR-3::GFP. Dorsal and ventral edges of the heads are outlined. (A) Inverted LUTs all at the same exposure settings. (B) Merged MYMR-3::GFP and Hoechst confocal micrographs taken with automatic exposure settings. Zoomed-in insets of posterior bulb areas are shown at right. (C) Merged GFP::NUMR-1 and Hoechst confocal micrographs taken with automatic exposure settings. Posterior bulbs are outlined. (A-C) Scale bars are 20 μm.

### MYMR-3::GFP is distinct from DCAP-1 and GTBP-1 markers of P-bodies and stress granules

MYMR-3::GFP localization in the pharynx superficially resembles cytoplasmic P-bodies, which are found in many tissues and regulate mRNA decapping and turnover (Sun *et al*. 2011). DCAP-1 is an ortholog of human mRNA decapping complex subunit DCP1. DCAP-1::RFP is a marker for *C. elegans* P-bodies (Sun *et al*. 2011) and DCAP-1::RFP granules are abundant in the pharynx (Fig. S4B). We cannot completely rule out rare exceptions, but the vast majority of MYMR-3::GFP puncta induced with cadmium or chaetocin are distinct from DCAP-1::RFP granules (Fig. S4B). Stress granules are another type of cytoplasmic condensate in animal cells; they form during diverse stressors including heat-shock, pro-oxidants, infection, and lack of nutrients to regulate protein translation (Riggs *et al*. 2020; Desai *et al*. 2026; Zang *et al*. 2026). To determine if MYMR-3::GFP is a component of stress granules, we obtained an endogenous tagRFP-tagged allele of GTBP-1 (G-terminus-binding protein-1), which is an ortholog of human G3BP1 and G3BP2 (GTPase-activating protein-binding protein 1/2) (Kuo *et al*. 2020; Abbatemarco *et al*. 2021). We find that GTBP-1::tagRFP is expressed in the pharynx and forms puncta after heat shock, but not during exposure to cadmium or chaetocin. Therefore, MYMR-3 localization is likely distinct from previously described cytoplasmic RNA-associated granules.

### mymr-3 and numr-1/2 act in parallel genetic mechanisms to promote resistance to chaetocin

The pharynx and intestine are directly exposed to ingested toxins and are required for nutrient processing and growth. Cadmium, ETP mycotoxins, and tannic acid are not acutely toxic to worms and instead slow larval growth and development (Saul *et al*. 2010; Wu *et al*. 2019; Abraham *et al*. 2024). Consistent with low basal expression and condition-specific functions, worms with complete deletions of *numr-1/2(sybDf10)* and/or *mymr-3(syb10503)* are superficially wild type with larvae that grow at the same rate as N2 wild type worms when measured with cytometry (BIOSORT) (Fig. S6A) (Abraham *et al*. 2024).

We recently demonstrated that larval growth in *numr-1/2(sybDf10)* worms is not sensitive to chaetocin but highly sensitive to the more toxic analog chetomin relative to wild type worms (Abraham *et al*. 2024). Here, deletion of *mymr-3* alone had no significant effect on growth with cadmium, chaetocin, chetomin, gliotoxin, or tannic acid (Figs. 7B and S6B). We made double mutant *mymr-3(syb10503)*;*numr-1/2(sybDf10)* worms by crossing to test a potentially sensitized background. Relative to wild type worms, larval growth of these double mutants was partially sensitive to chaetocin, highly sensitive to chetomin, and similar to wild type worms in cadmium, gliotoxin, or tannic acid (Figs. 7B and S5C). We confirm here that growth of *numr-1/2(sybDf10)* worms is not sensitive to chaetocin but highly sensitive to chetomin similar to *mymr-3(syb10503)*;*numr-1/2(sybDf10)* double mutants (Fig. 7C). Extrachromosomal arrays carrying full-length *mymr-3* genomic DNA increased growth of *mymr-3(syb10503)*;*numr-1/2(sybDf10)* double mutants but not wild type worms confirming the role of *mymr-3* (Fig. S7). These results suggest that MYMR-3 and NUMR-3 promote resistance to chaetocin *via* parallel genetic mechanisms and is consistent with their physical separation, i.e., MYMR-3 in the cytoplasm of pharynx and NUMR-1/2 in the nuclei of pharynx and intestine.

**Figure 7.**
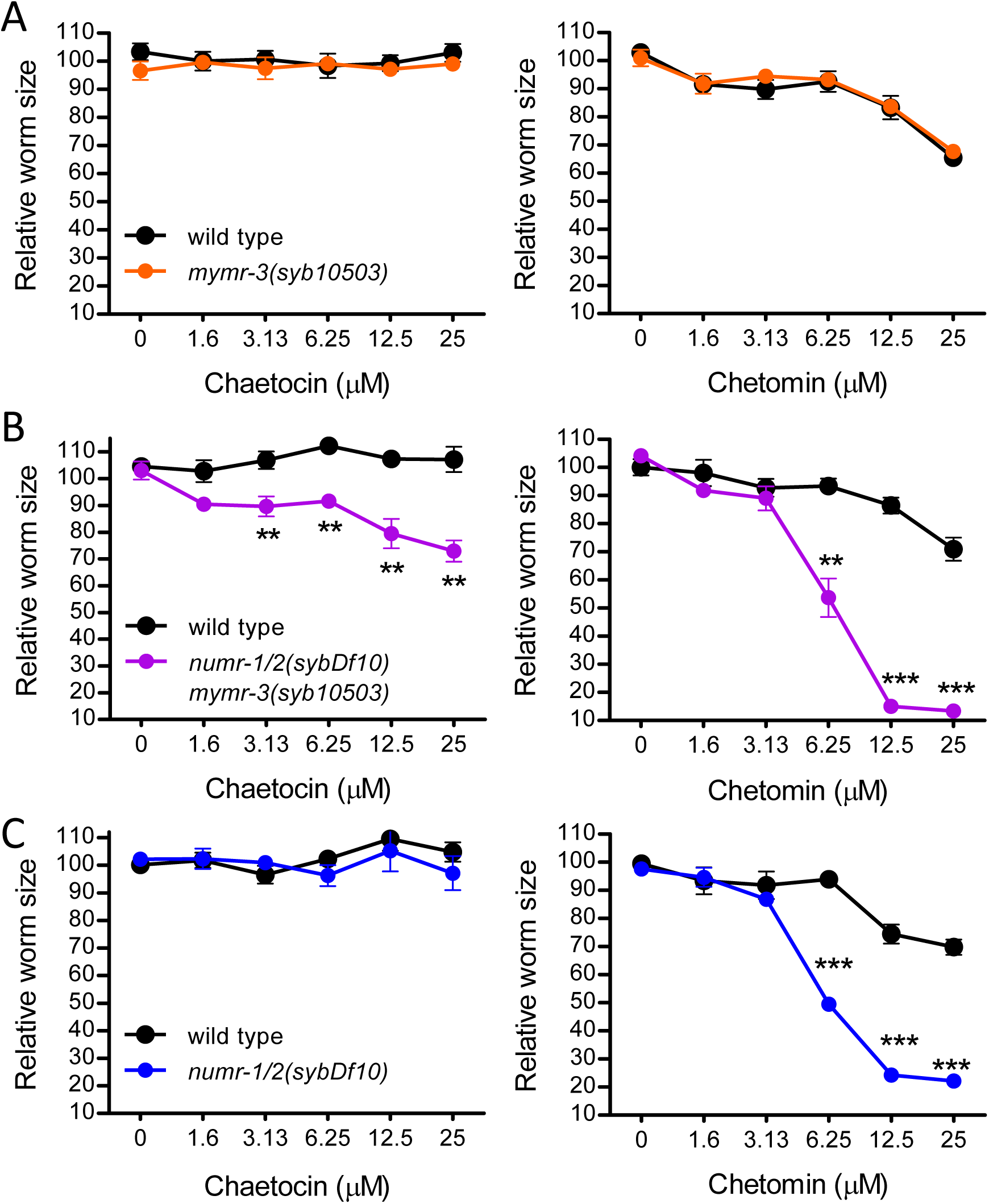
Loss of *mymr-3* and *numr-1/2* increases sensitivity to chaetocin. Relative worm size (extinction coefficient) of wild type and *numr-1/2(sybDf10);mymr-3(syb10503)* deletion worms after two days of growth with cadmium, chaetocin, chetomin, or gliotoxin. N = 6 replicate wells each seeded with 70 L1 larvae from three trials for each dose. Mean ± standard error. \**p* < 0.05, \*\**p* < 0.01 and \*\*\**p* < 0.001 relative to wild type worms at the same dose.

### Model and perspectives

A model summarizing our results is shown in Figure 8. MYMR-3 is structurally related to NUMR-1/2 and *mymr-3* and *numr-1/2* are induced by cadmium or chaetocin. Metallothioneins are regulated by HIZR-1 in *C. elegans* and MTF1 in insects and mammals (Rutherford and Bird 2004; Warnhoff *et al*. 2017). MYMR-3 and NUMR-1/2 are structurally distinct from these canonical metal-response proteins and their genes are regulated independently (Figs. 1 and S1) and (Earley *et al*. 2021).

**Figure 8.**
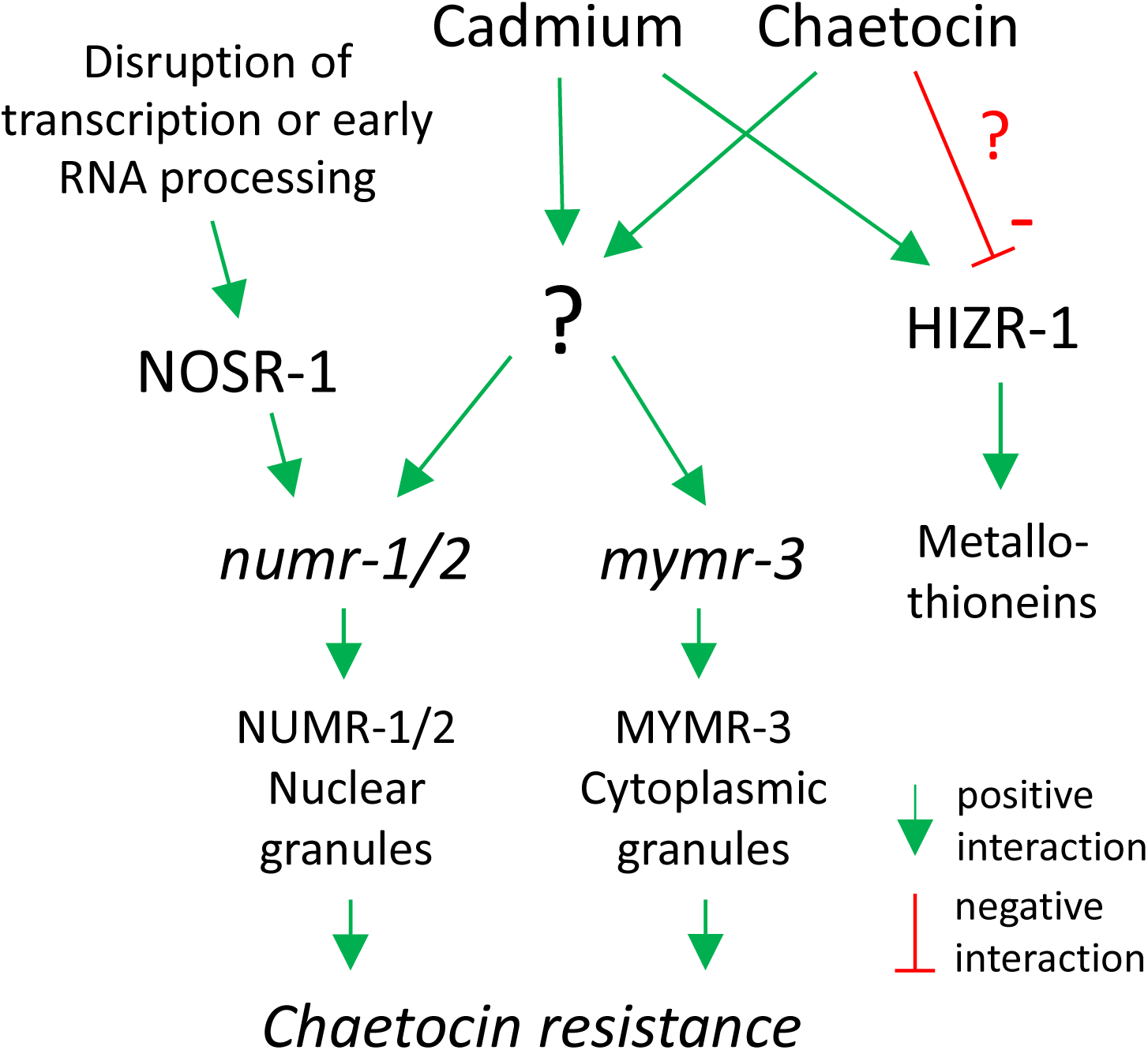
Model of *numr-1/2* and *mymr-3* responses to cadmium, chaetocin, and disruption of nuclear RNA processing..

We and others previously demonstrated that *numr-1/2* is strongly activated by genetic or pharmacological disruption of RNA synthesis or processing consistent with functions inside the nucleus (Wu *et al*. 2019; Hong *et al*. 2024). Zinc finger folds stabilize RNA polymerases, transcription factors, and splicing factors and many RNA functions and are sensitive to metal stress (Falchuk *et al*. 1978; Mazus *et al*. 1984; Hartwig 2001). The low sensitivity of *mymr-3* to actinomycin D and loss of integrator complex subunits compared to *numr-1/2* suggests that MYMR-3 may play a reduced role in responding to early RNA processing errors in agreement with localization outside the nucleus (Figs. S1 and S3). NOSR-1 is required for activation of *numr-1/2* by disruption of transcription or early RNA processing but not by cadmium or chaetocin (Fig. 5) and (Hong *et al*. 2024). These results are consistent with a distinct pathway for sensing metal dyshomeostasis and activating *numr-1/2* and *mymr-3*. We previously failed to identify a direct and specific *numr-1/2* regulator using a genome-wide RNAi screen with cadmium (Tabarraei *et al*. 2023). Doses of cadmium required to strongly activate *numr-1/2* are highly toxic and loss of upstream regulators would be expected to cause lethality or arrest. Chaetocin induces *numr-1/2* and *mymr-3* more selectively with less toxicity (Figs. 2, 7, and S6). Fungal ETPs are also biologically, ecologically, and medically relevant toxins and pre-clinical drugs (Jiang *et al*. 2021; Huber 2022; Wang *et al*. 2023). Future genetic screens for mutants that fail to induce *numr-1/2* and *mymr-3* in chaetocin may be able to overcome limitations of our prior cadmium screen and identify the upstream regulatory mechanism.

MYMR-3 and NUMR-1/2 share properties with other condensate-forming proteins. P62 (Sequestosome 1, SQSTM1) is a well-studied protein with an N-terminal PB1 domain and largely disordered C-terminal tail; P62 PB1 domains oligomerize into filaments that promote condensation and alignment of C-terminal tails for interactions with substrates destined for turnover by autophagosomes (Jakobi *et al*. 2020; Berkamp *et al*. 2025). Low complexity disordered domains can dynamically and undergo liquid-liquid phase separation (LLPS) (Hyman *et al*. 2014; Shorter 2019) and could contribute to condensation within MYMR-3 and NUMR-1/2.

Although synthetic His-rich tags are used for metal affinity purification, little is known about their natural roles in homeostasis (Aziz *et al*.; Gupta *et al*. 2002; Favreau *et al*. 2007; Uchida *et al*. 2022; Essig *et al*. 2024). Unlike thiol in cysteine-rich metallothionein, imidazole in histidine is not redox sensitive and can mediate dynamic interactions with metals and small molecules *via* shuttling among low-affinity sites (Bafaro *et al*. 2015). Metal-binding His/Gly-rich sequences like those in MYMR-3 and NUMR-1/2 (Fig. 2) are being investigated as chaperones in plant metallohistin, snake venom peptides, and human His-rich glycoprotein (HRG) and as sensors in zinc transporters (Gupta *et al*. 2002; Bosshart and Heinzelmann 2003; Favreau *et al*. 2007; Ronca and Raggi 2015; Brasili *et al*. 2016; Ronca and Raggi 2018; Wa Tly *et al*. 2022). Within nuclei, His-repeat proteins are common and have also been shown to promote localization to nuclear speckles, condensates that help organize transcription and pre-mRNA processing (Salichs *et al*. 2009). High protein concentrations and metal ions have been shown to trigger condensation of His-rich IDPs *in vitro* and in neurodegeneration-associated protein tau raising the possibility of metal-induced dynamics (Jiji *et al*. 2017; Wiech *et al*. 2021; La Rocca *et al*. 2022; Soltys *et al*. 2023). Future mutagenesis studies will help determine the functions of PB1, His/Gly-rich, and His-repeat domains in MYMR-2 and NUMR-1/2 localization, condensate formation, and resistance to mycotoxin ETPs. Condensates concentrate and organize proteins and RNA, and therefore, identification of MYMR-3 and NUMR-1/2 condensate constituents *via* purification and colocalization is likely to provide key functional insights.

## Supporting information

Table S1 Strains

Table S2 Primers

Table S3 RNAseq

## ACKNOWLEDGEMENTS

Some strains were provided by the *Caenorhabditis* Genetics Center, which is funded by NIH Office of Research Infrastructure Programs (P40 OD010440). The BIOSORTER used for screening was obtained with NIH grant S10-OD012006.

