## Supplementary material for "Non-canonical metal response proteins MYMR-3 (mycotoxin and metal-responsive-3) and NUMR-1/2 form distinct cytoplasmic and nuclear condensates": Table S1 Strains

Table S1. *C. elegans* strains used

| Strain | Genotype - details | Citation |
| --- | --- | --- |
| N2 Bristol | | (BRENNER 1974) |
| WU1500 | *hizr-1(am286)* | (WARNHOFF *et al.* 2017) |
| JCP294 | *ints-6(t1903) IV* | (GOMEZ-ORTE *et al.* 2019) |
| QV151 | *qvIs4[numr-1p::GFP]* | (WU *et al.* 2019) |
| QV320 | *qvIs4[numr-1p::GFP];vsIs33[dop-3p::RFP]* | (WU *et al.* 2019) |
| QV385 | *kbEx154*[*mymr-3p*::*wrmScarlet*] | This study |
| QV388 | *qvIs4*;*kbEx154* | This study |
| QV409 | *nosr-1(tm10035)* - deletion and frameshift outcrossed 4x | This study |
| QV393 | *nosr-1(tm10035)*;*qvIs4[numr-1p::GFP]* | This study |
| QV394 | *nosr-1(tm10035)*;*kbEx154[mymr-3p::wrmSclt]* | This study |
| PHX10443 | *mymr-3(syb10443[mymr-3::gfp])* – SunyBiotech knock-in C-terminus tag | This study |
| SHG2690 | *numr-1(ust513[gfp::numr-1]* - knock-in N-terminus tag | (HONG *et al.* 2024) |
| WBM1688 | *scpl-4(wbm108[scpl-4::wrmScarlet]*) | (VALERA-ALBERNI *et al.* 2024) |
| QV405 | *MYMR-3(syb10443);scpl-4(wbm108[scpl-4::wrmScarlet]* | This study |
| HZ504 | *him-5(e1490);bpIs37 [dcap-1p::dcap-1::DsRed + rol-6(su1006)]* | (SUN *et al.* 2011) |
| QV404 | *mymr-3(syb10443);bpIs37[dcap-1p::dcap-1::DsRed + rol-6(su1006)]* | This study |
| JH3308 | *gtbp-1(ax5000[gtbp-1::tagRFP])*I | (LEE *et al.* 2020) |
| QV402 | *mymr-3(syb10503)* - SunyBiotech CRISPR Cas9 deletion outcrossed 4x | This study |
| QV335 | *numr-1;numr-2(sybDf10)* - CRISPR Cas9 deletion outcrossed 4x | (ABRAHAM *et al.* 2024) |
| QV400 | *numr-1;numr-2(sybDf10); mymr-3(syb10503)* | This study |
| QV419 | *numr-1;numr-2(sybDf10);mymr-3(syb10503);kbEx157[mymr-3 gDNA, myo-2::tdtom]* | This study |
| QV420 | *numr-1;numr-2(sybDf10);mymr-3(syb10503);kbEx158[mymr-3 gDNA, myo-2::tdtom]* | This study |
| QV423 | *kbEx161[mymr-3 gDNA, myo-2::tdtom]* | This study |
| QV424 | *kbEx162[mymr-3 gDNA, myo-2::tdtom]* | This study |
| *mymr-3* is W03G1.5 | | |
