## Supplementary material for "Non-canonical metal response proteins MYMR-3 (mycotoxin and metal-responsive-3) and NUMR-1/2 form distinct cytoplasmic and nuclear condensates": Table S2 Primers

Table S2. Primers used

| Primer | Sequence |
| --- | --- |
| rpl-2 F | CTTTCCGCGACCCATACAA |
| rpl-2 R | CACGATGTTTCCGATTTGGAT |
| numr-1 qF1 | AGACGTCACTGTTTTGGTGGA |
| numr-1 qR1 | CCGAATCCTCCAGTTGGACC |
| W03G1.5 F | CAAGGTCGACTTTGCCAACATT |
| W03G1.5 R | ATCATCCTCATCGTCTTCGCTC |
| mtl-2 F | CTGCCAGTGAGAAGAAATGC |
| mtl-2 R | CGAACAATATCAATAGTAGGAATTTG |
| *mymr-3* is W03G1.5 | |
